# TractionNet: Pretrained Visual Representations for Cellular Traction Force Inference

**DOI:** 10.64898/2026.12.23.776589

**Authors:** Hongfu Lou, Jie Yan

## Abstract

Cellular traction forces regulate adhesion, migration, and mechanotransduction, yet their measurement by traction force microscopy requires specialized experimental procedures. Recent advances have enabled traction force reconstruction from protein fluorescence images, but the limited availability of experimentally paired fluorescence and force measurements remains a major challenge for data driven mechanical inference. Here, we introduce TractionNet, a pretrained visual representation fusion framework designed to improve cellular traction force inference from limited biological training data. TractionNet preserves a task-specific ConvNeXt U-Net backbone while integrating frozen multilayer DINOv2 representations through zero-initialized multiscale residual adapters to reconstruct spatially resolved traction forces one fluorescence frame at a time, using normalization statistics from the recorded sequence. Evaluated on 4,518 paired fluorescence images and traction force measurements from only 31 independent mouse embryonic fibroblasts, TractionNet achieved a mean Pearson correlation of *R* = 0.702 across individual cells. Ablation experiments demonstrated the importance of pretrained visual representations for accurate traction force reconstruction. Without additional training or target domain force calibration, TractionNet achieved higher spatial correlations of traction magnitude than U-Net across external U2OS and MDCK datasets. These findings demonstrate that pretrained visual representations can complement task-specific convolutional features to improve cellular traction force reconstruction, highlighting their potential for mechanical inference from fluorescence microscopy when independent biological training samples are limited.

**Significance:** Schmitt and colleagues recently demonstrated that cellular traction forces can be inferred from fluorescence images of focal adhesion proteins. Building on their pioneering work and experimental datasets, we investigated whether visual representations pretrained on natural images could improve mechanical inference when independent biological training samples are limited. We show that incorporating pretrained visual representations substantially improves traction force reconstruction across 31 individual fibroblasts. The improvement in spatial traction magnitude prediction extends across cell types and adhesion proteins without additional training. These findings highlight the potential of visual pretraining to enhance quantitative inference of cellular mechanics from fluorescence microscopy.

## 1 Introduction

Mechanical forces play essential roles in cell migration, adhesion, lineage specification, and mechanotransduction [1–4]. Traction force microscopy (TFM) enables quantitative measurements of forces generated by cells through substrate deformation, but requires specialized substrate preparation and computational reconstruction [5–8]. An alternative approach is to infer cellular mechanics from the spatial organization of mechanically responsive proteins. Among proteins associated with adhesions, Zyxin is particularly relevant because its recruitment and spatial organization respond to mechanical tension and cytoskeletal remodeling [9–12]. Consequently, Zyxin fluorescence may encode spatial information about cellular force transmission, providing a biological basis for traction inference from fluorescence images.

Deep learning has improved the numerical reconstruction of traction fields from substrate displacements [13, 14], and recent work has further demonstrated the feasibility of predicting cellular traction directly from images of focal adhesion proteins [15]. This finding highlights the importance of understanding the factors that determine the reliability of mechanical information extracted from protein fluorescence images. Force reconstruction represents a challenging inverse problem, as spatially heterogeneous traction fields must be inferred from indirect molecular measurements [16, 17]. Notably, previous findings on the contribution of cell morphology to force prediction suggest that mechanically informative features extend beyond local fluorescence intensity alone [15]. Extracting such information remains challenging because obtaining large datasets of paired fluorescence images and quantitative traction force measurements requires specialized and resource intensive experiments. Although time-lapse microscopy can generate thousands of images, repeated observations of the same cells do not provide an equivalent number of independent biological samples. The limited availability of independent training cells, together with variations in cell morphology and fluorescence characteristics, presents additional challenges for generalization across experimental conditions. Visual Transformers and self-supervised visual pretraining offer a potential strategy for improving the representation of these spatial features [18, 19]. In particular, DINOv2 learns transferable visual representations from large scale image data [19], raising the possibility that pretrained features could improve the extraction of information related to traction from fluorescence images.

Pretrained visual representations have demonstrated considerable potential for transferring information learned from large image collections to downstream prediction tasks [18, 19]. Recent studies have further explored the integration of pretrained visual features with convolutional and U-shaped architectures for medical image analysis [20, 21]. These approaches provide a foundation for combining general visual representations with task-specific spatial features, although their applicability to quantitative cellular traction force inference remains to be established. Cellular traction inference presents a distinct challenge because the objective is not to identify a morphological structure, but to reconstruct a continuous mechanical field from indirect fluorescence measurements. This task requires spatially precise representations of local fluorescence patterns while potentially benefiting from broader contextual information about cellular organization. Motivated by the limited availability of mechanically labeled cells, we investigate whether combining pretrained visual representations with convolutional features learned specifically for traction force inference can improve the reconstruction of spatially resolved mechanical fields.

Here, we introduce TractionNet, a pretrained visual representation fusion framework for cellular traction force inference with limited independent biological training samples. Rather than replacing the task-specific convolutional encoder with a pretrained vision transformer, TractionNet retains a dedicated ConvNeXt-based U-Net pathway and incorporates frozen multilayer DINOv2 representations through zero-initialized multiscale residual adapters. This approach separates general visual representation learning from supervised mechanical inference, allowing visual features learned from large image collections to be reused without updating the pretrained encoder. We evaluate whether this strategy improves traction reconstruction in mouse embryonic fibroblasts, investigate the contributions of visual pretraining and feature integration through ablation experiments, and assess transferability across external U2OS and MDCK datasets. Together, these experiments examine the potential of pretrained visual representations to improve the accuracy and generalizability of fluorescence-based mechanical inference.

## 2 Results

### 2.1 TractionNet integrates pretrained visual representations

We developed TractionNet to integrate pretrained visual representations into a task-specific convolutional network for traction force reconstruction. The architecture builds upon the ConvNeXt U-Net framework introduced by Schmitt et al. [15], with modifications to the encoder and decoder, and incorporates frozen DINOv2 representations through multiscale feature fusion (Fig. 1). The convolutional pathway learns task-specific spatial features directly from Zyxin fluorescence images, while the pretrained DINOv2 branch leverages the self-attention mechanism of the Vision Transformer architecture to capture broader spatial context and provide complementary visual representations. Both branches operate on the same fluorescence frame, with branch-specific input preprocessing. TractionNet contained approximately 0.36 million trainable parameters, while the 86.6 million parameters of the DINOv2 backbone remained frozen throughout training.

**Figure 1.**
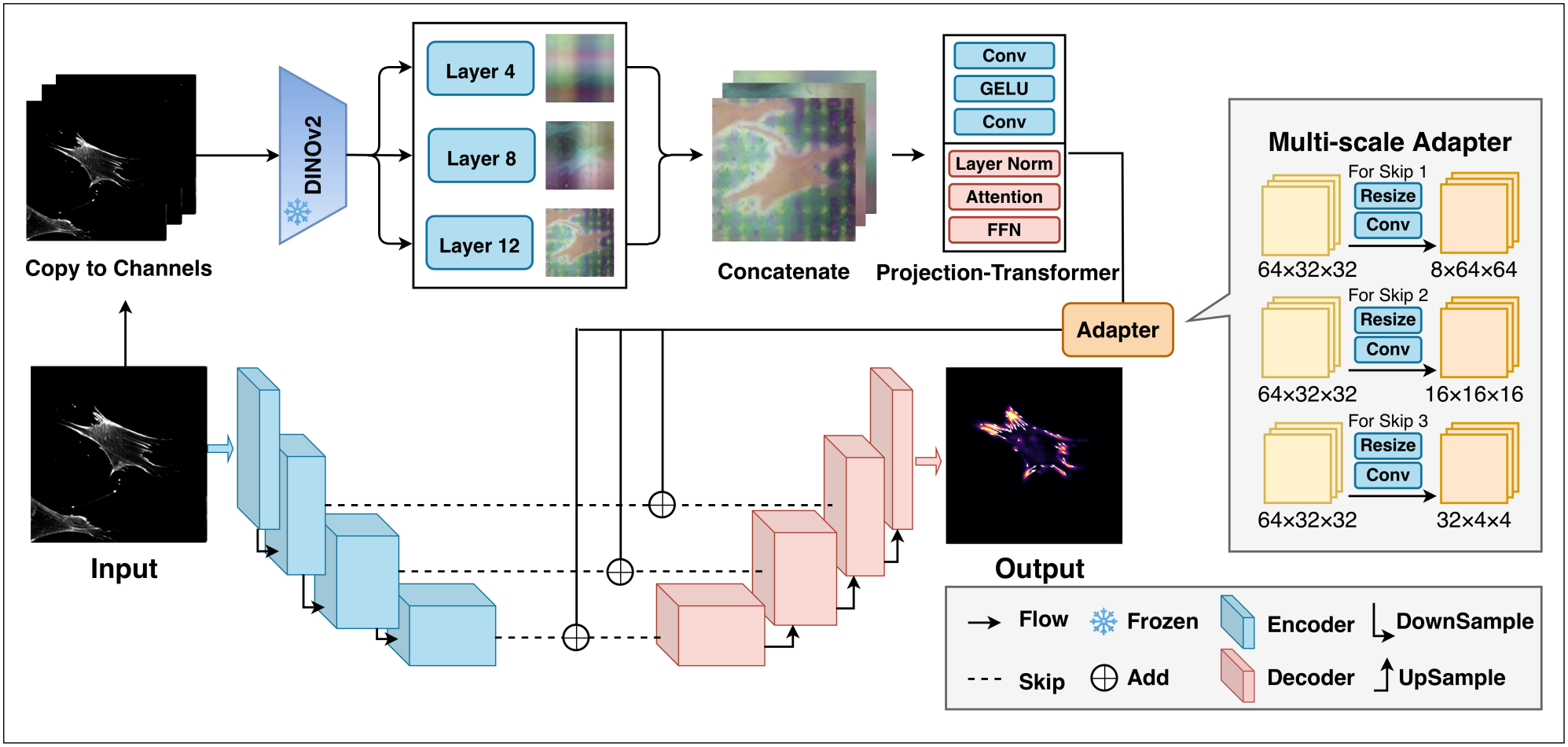
Architecture of TractionNet for traction force reconstruction from fluorescence images. Each normalized fluorescence frame is processed by a convolutional U-Net pathway and a frozen DINOv2 visual encoder. Intermediate representations from DINOv2 transformer blocks 4, 8, and 12 are concatenated (2,304 channels), projected to 64 channels, and integrated by a spatial Transformer. Three adapters initialized with zero output inject the resulting representations into the corresponding U-Net skip connections. The prediction head estimates traction magnitude and orientation, which are converted into two-dimensional traction force vectors.

The pretrained DINOv2 representations are integrated into three U-Net skip connections through scale-specific convolutional adapters. Each adapter adjusts the spatial resolution and channel dimensions of the pretrained features to match those of the corresponding U-Net features. The adapted representations are then added to the skip connections, as described in Eq. 1, allowing the decoder to combine pretrained visual information with features learned specifically for traction force reconstruction. To avoid introducing additional signals from DINOv2 at the beginning of training, the adapters are initialized to produce zero output. As training proceeds, their parameters are updated to learn how the pretrained representations can contribute to traction force reconstruction.

Rather than directly predicting Cartesian traction components, TractionNet estimates traction magnitude 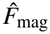 and orientation 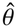 at each spatial location. The predicted quantities are then converted into two-dimensional traction vectors according to 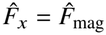 cos 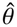 and 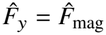 sin 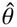. The model processes each normalized fluorescence frame independently, including during experimentally induced changes in cellular contractility.

### 2.2 Pretrained visual representations improve traction force reconstruction

We evaluated TractionNet using 4,518 paired fluorescence and traction images from only 31 independent mouse embryonic fibroblasts (MEFs) after quality control (Fig. 2A). To assess its performance on previously unseen cells, we divided the 31 cells into three groups containing 11, 12, and 8 cells, respectively. In each round, the model was trained using cells from two groups and tested on cells from the remaining group. This procedure was repeated three times so that every cell was included in the test set exactly once. Importantly, all images from the same cell were kept together to prevent the model from being trained and tested on different images of the same cell.

**Figure 2.**
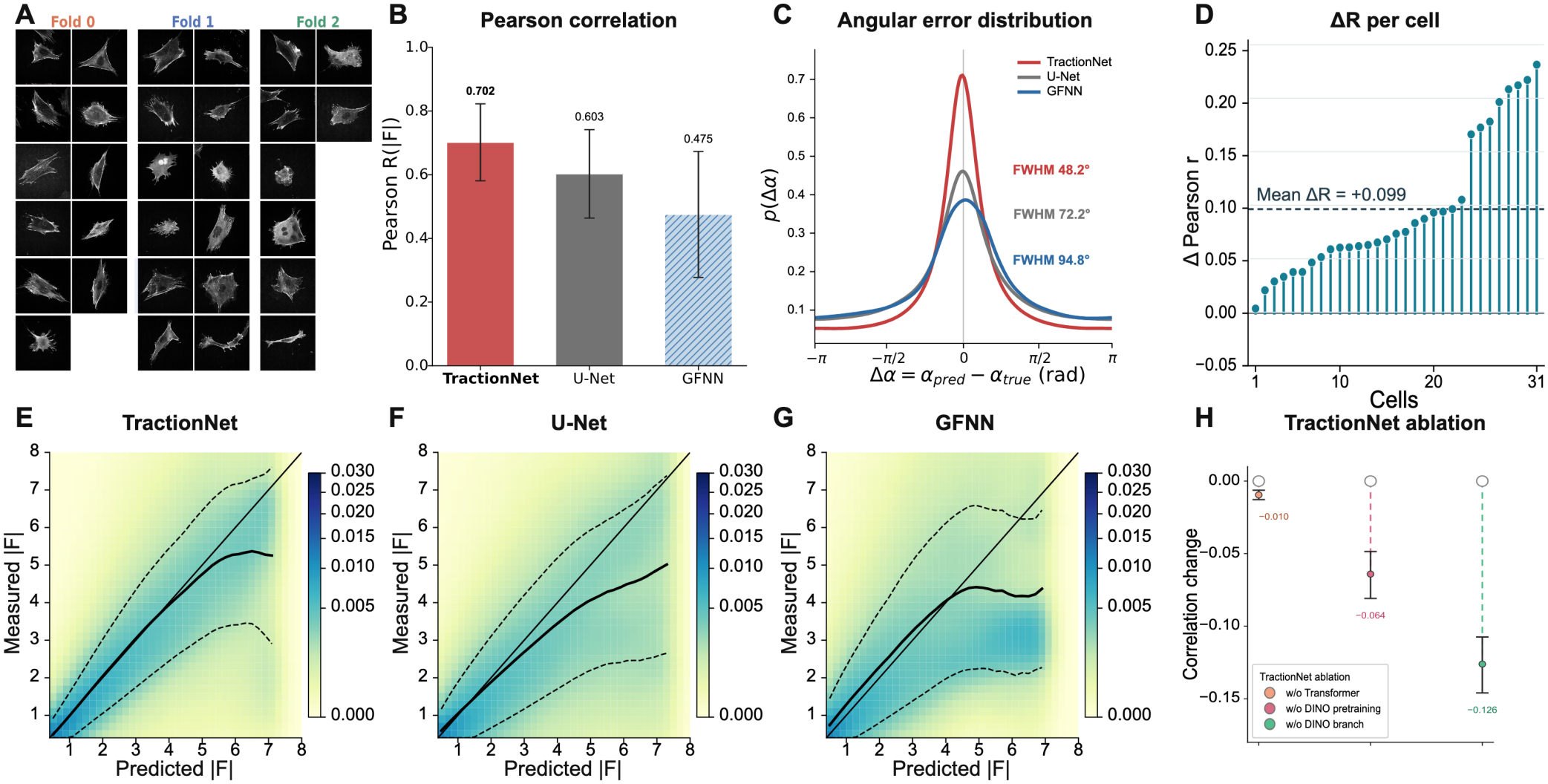
Quantitative evaluation of traction force reconstruction in mouse embryonic fibroblasts (MEFs). (A) Threefold cross-validation with 31 cells partitioned at the cell level. (B) Pearson correlations between predicted and measured traction magnitudes for TractionNet, U-Net, and GFNN. Bars and error bars represent the mean and standard deviation across 31 held-out cells, with correlations averaged across frames and random seeds for each cell. TractionNet and U-Net were evaluated over valid regions of full frames using a normalized force threshold of 0.4, and GFNN, shown as a hatched bar, was evaluated on its native 256 × 256 window using a threshold of 0.5. (C) Distributions of signed angular differences between predicted and measured traction directions, with the full width at half maximum (FWHM) indicated for each model. (D) Improvement in Pearson correlation for individual cells, defined as Δ*R* = *R* (TractionNet) − *R* (U-Net). Cells are ordered by increasing Δ*R*, and the horizontal dashed line indicates the mean improvement. (E–G) Conditional density distributions *p* (|**F**_meas_|||**F**_pred_|) for TractionNet, U-Net, and GFNN, respectively (Eq. 5). The diagonal line indicates perfect agreement, and the solid and dashed curves indicate the conditional mean and one standard deviation, respectively. Panels C and E–G use the valid regions and a normalized force threshold of 0.4, with GFNN evaluated on its native 256 × 256 window. (H) Ablation analysis of pretrained visual representations and spatial Transformer integration. The three variants omit the spatial Transformer, replace DINOv2 with a frozen randomly initialized ViT, or remove the entire DINOv2 branch. Filled circles show the mean paired change in Pearson correlation (variant minus TractionNet) across 31 held-out cells. Error bars show 95% percentile confidence intervals from 10,000 paired bootstrap resamples of cells. All ablation variants were trained and evaluated using the same cell-level folds, random seeds, and training-fold-only force normalization protocol as the full TractionNet model.

TractionNet achieved a mean cell-level Pearson correlation of *R* = 0.702, compared with *R* = 0.603 for U-Net and *R* = 0.475 for GFNN under their respective evaluation procedures (Fig. 2B). All three models were trained on the same cell-level partitions. In the whole-frame evaluation, TractionNet improved correlation in all 31 held-out cells relative to U-Net, with a mean paired gain of Δ*R* = 0.099 (95% cell bootstrap CI, 0.077–0.123, Fig. 2D). The full widths at half maximum (FWHM) of the signed angular difference distributions were 48.2°, 72.2°, and 94.8° for TractionNet, U-Net, and GFNN, respectively (Fig. 2C). The mean absolute angular error was 46.4° for TractionNet, compared with 61.4° for U-Net and 61.9° for GFNN.

Conditional density analysis, as defined in Eq. 5, provided a more detailed comparison between predicted and experimentally measured traction magnitudes (Fig. 2E–G). Compared with U-Net and GFNN, TractionNet exhibited a conditional mean closer to the identity line, together with smaller conditional standard deviations over much of the evaluated force range.

Ablation experiments revealed distinct contributions from visual pretraining and spatial feature integration (Fig. 2H). Removing the spatial Transformer produced a small reduction in correlation (Δ*R* = −0.010). Replacing the pretrained DINOv2 encoder with a frozen, randomly initialized encoder of the same architecture reduced the mean Pearson correlation by 0.064 relative to the full TractionNet model (to *R* = 0.638). This result indicates that the pretrained weights contribute to reconstruction accuracy beyond the capacity provided by the additional feature-extraction branch. Removing the DINOv2 branch entirely produced a larger decrease of 0.126, reducing the mean Pearson correlation from *R* = 0.702 to *R* = 0.576. Comparing these two ablations suggests that both the additional feature-extraction pathway and its pretrained representations contribute to the performance of TractionNet, with the pretrained representations providing a substantial additional benefit.

### 2.3 TractionNet improves spatial reconstruction of cellular traction forces

The improvements in prediction accuracy were also reflected in the spatial organization of reconstructed traction fields (Fig. 3). Cellular traction forces are spatially heterogeneous, with localized regions of elevated traction associated with focal adhesions and interactions between cells and the substrate [16, 17, 22]. Accurate reconstruction therefore requires not only predicting the overall force magnitude but also preserving the spatial distribution of regions with elevated traction.

**Figure 3.**
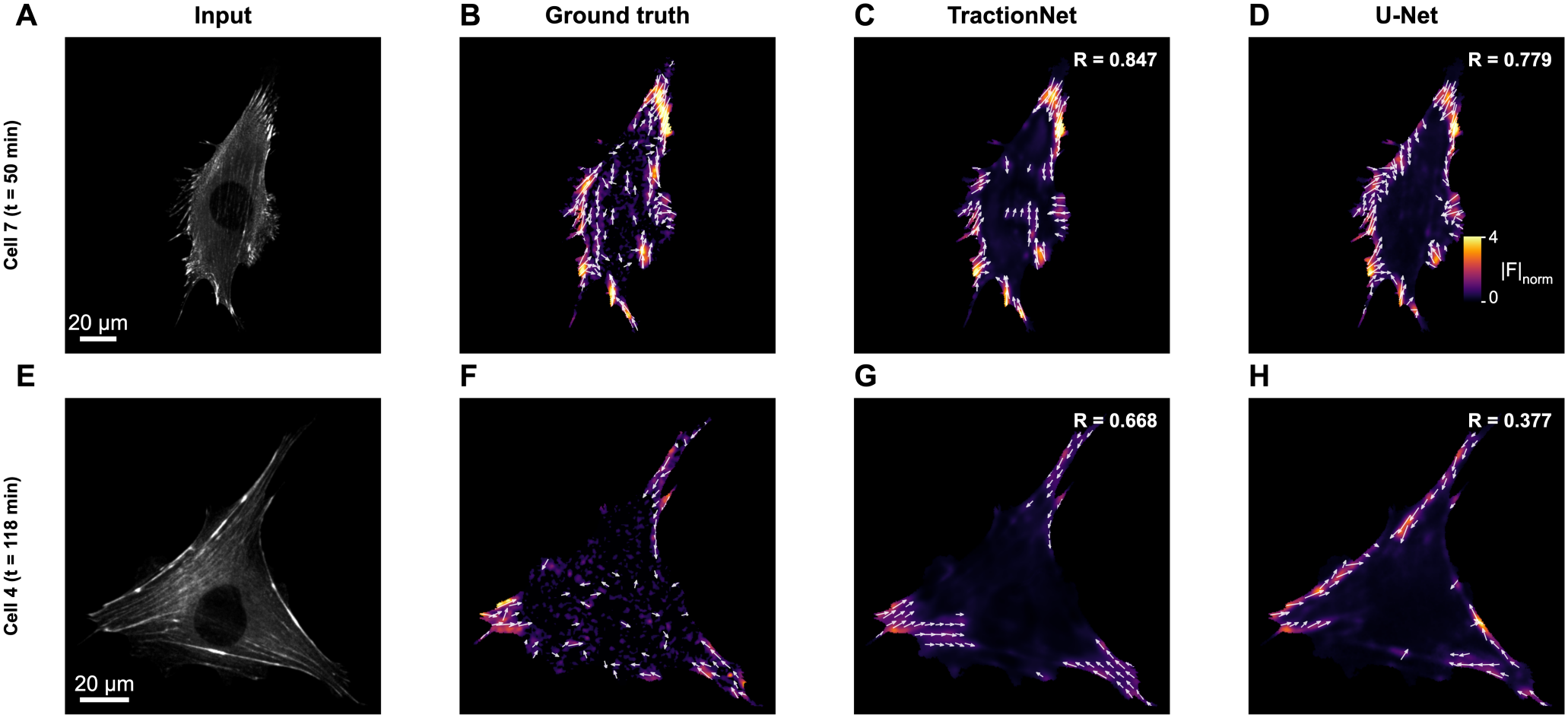
Representative spatial reconstructions of cellular traction forces in MEFs. (A–D) Zyxin fluorescence image, experimentally measured traction field, TractionNet prediction, and U-Net prediction for a representative MEF cell, respectively. (E–H) Corresponding results for a second representative MEF cell. Color indicates normalized traction magnitude |**F**|_norm_ on a common scale from 0 to 4. Measured and predicted traction fields within each row share the same force normalization scale estimated from training cells (Methods 4.1). Arrows indicate traction direction and relative magnitude. The scale bars in (A) and (E) are 20 µm. Pearson correlations were calculated over the valid region of each full frame. The examples were selected to illustrate differences in spatial traction reconstruction between TractionNet and U-Net.

In the first representative cell (Fig. 3A–D), TractionNet achieved a Pearson correlation of *R* = 0.847, compared with *R* = 0.779 for U-Net. Both models captured the major regions with elevated traction, but TractionNet more closely reproduced the localization and spatial extent of the experimentally measured forces. In the second representative cell (Fig. 3E–H), TractionNet achieved a Pearson correlation of 0.668, substantially exceeding the 0.377 obtained by U-Net. In this example, TractionNet better preserved the localized regions of elevated traction, whereas U-Net produced a more diffuse reconstruction that failed to capture several prominent spatial features of the measured force field.

These examples illustrate that the improvements achieved by TractionNet extend beyond global agreement in traction magnitude. By more accurately reproducing localized traction patterns and spatial force heterogeneity, TractionNet provides a more faithful reconstruction of the mechanical organization of individual cells. Together with the benchmark across cells and ablation results, these observations support the contribution of pretrained visual representations to spatially resolved force inference from fluorescence microscopy.

### 2.4 TractionNet transfers across cell types without target domain force calibration

To investigate whether the improvements achieved by TractionNet extend beyond the cell type used for training, we evaluated models trained on MEFs on external U2OS and MDCK datasets without additional training or fine tuning (Fig. 4). We evaluated five cells from U2OS batch 1 (301 frames), 10 of the 12 cells from U2OS batch 2 (1,210 frames), and 25 MDCK cells from 17 clusters (1,041 frames). These datasets differ from the MEF training data in cellular morphology and experimental conditions, with the MDCK dataset additionally using paxillin rather than Zyxin fluorescence. To evaluate spatial generalization, we calculated the correlation between predicted and measured traction fields across all cells in each external dataset using raw, unthresholded measured traction fields and a fixed spatial validity region. No target-domain force baseline, force scale, or normalized-force threshold was used in this analysis. This evaluation therefore assesses the transferability of spatial traction patterns across distinct cellular and experimental contexts without requiring target domain force calibration. The correlation reflects the spatial pattern of traction magnitude and is independent of absolute force scale and vector orientation; angular errors on the external datasets are reported in the Supplementary Information.

**Figure 4.**
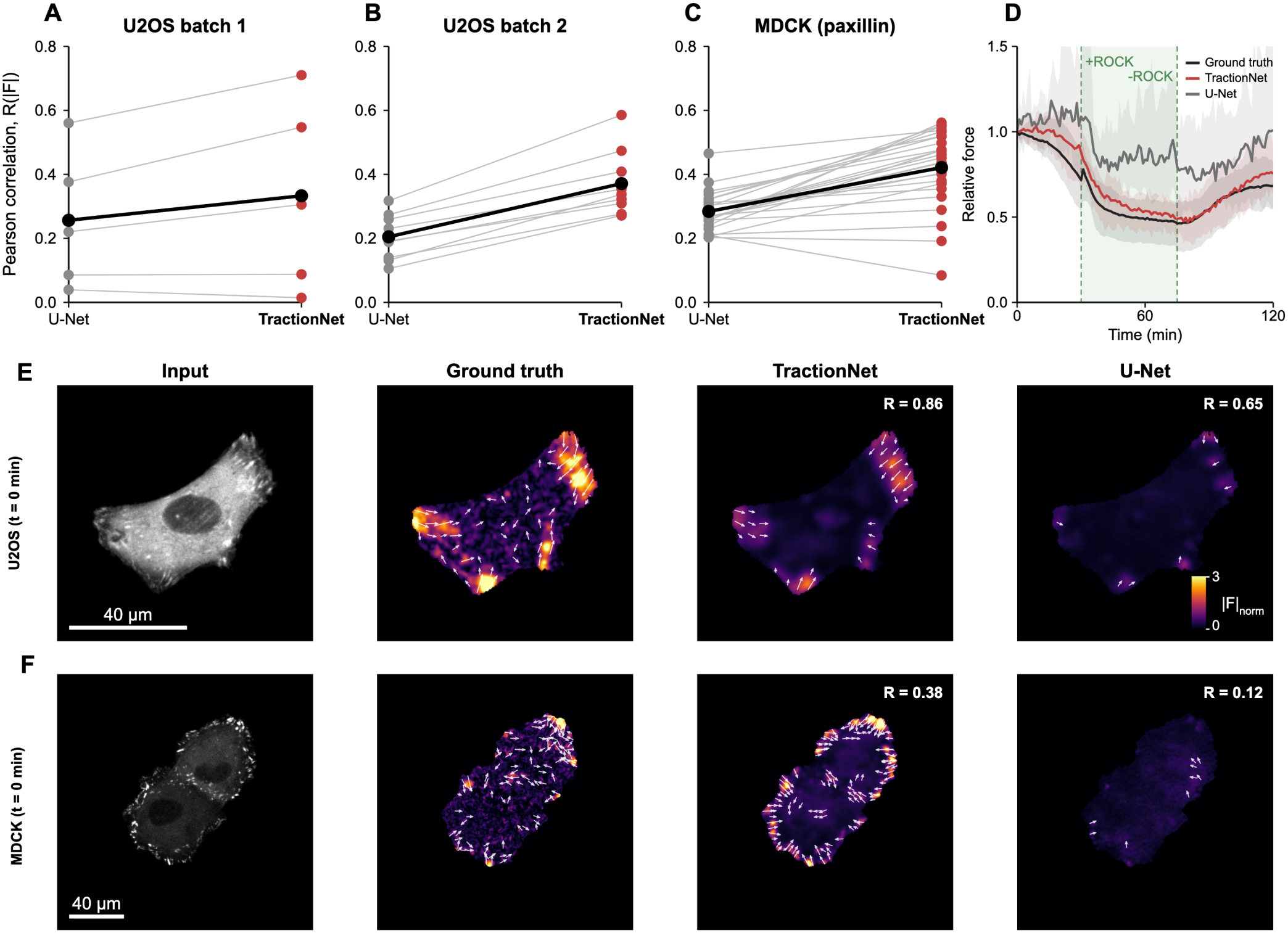
Transferability of TractionNet across cell types and fluorescence markers. (A–C) Paired comparisons of spatial Pearson correlations between predicted and measured traction magnitudes for U2OS batch 1 (5 cells), U2OS batch 2 (10 cells), and MDCK cells imaged for paxillin (25 cells in 17 clusters). Correlations were calculated within valid spatial regions against raw, unthresholded traction measurements without target domain force calibration, and averaged across frames and nine checkpoints for each cell. Each point represents one cell, with connecting lines indicating paired comparisons. (D) Relative traction magnitude during ROCK inhibition and washout in ten U2OS cells. Measured and predicted magnitudes were independently normalized to their respective values at *t* = 0 min for each cell before averaging. Dashed vertical lines indicate inhibitor addition at *t* = 30 min and washout at *t* = 75 min. Shaded regions indicate the 2.5th–97.5th percentile ranges across cells. (E,F) Spatial traction reconstructions for a U2OS cell (E) and an MDCK cell imaged for paxillin (F) at *t* = 0 min. The MDCK frame was selected to illustrate a challenging case with visibly different predictions. Each row shows the fluorescence input, measured traction, and predictions from TractionNet and U-Net. Colors indicate normalized traction magnitude on a display range of 0 to 3. Measured magnitudes were divided by 2.5 times the corresponding external acquisition group mean for visualization, while predictions retained the force scale established during MEF training. All panels within each row share the same crop and display mask, with the mask in (F) refined using fluorescence. Pearson correlations were calculated against raw, unthresholded measured traction magnitudes within the valid region.

TractionNet achieved higher Pearson correlations than U-Net across all three external datasets (Fig. 4A–C). In the first U2OS dataset, the mean Pearson correlation calculated across all five cells increased from *R* = 0.2565 for U-Net to *R* = 0.3331 for TractionNet, corresponding to a paired improvement of Δ*R* = 0.0766 (Fig. 4A). A larger improvement was observed in the second U2OS dataset, where the correlation increased from *R* = 0.2048 to *R* = 0.3713 (Δ*R* = 0.1665) across the ten included cells (Fig. 4B). Despite differences in absolute prediction accuracy between the two batches, TractionNet maintained its advantage across both independent U2OS acquisitions.

We further examined generalization to MDCK cells imaged using paxillin fluorescence rather than the zyxin fluorescence used for MEF training (Fig. 4C). TractionNet achieved a mean correlation across cells of *R* = 0.4212, compared with *R* = 0.2843 for U-Net (Δ*R* = 0.1370). Because the MDCK dataset differs from the training data in cell type, morphology, and fluorescence marker, this result supports the transferability of TractionNet under multiple simultaneous domain shifts, although the moderate absolute correlations indicate that substantial prediction errors remain.

Supplementary Table S5 reports the 95% confidence intervals for the mean paired differences in correlation and the mean absolute angular errors.

We next examined whether the transferred models could reproduce relative changes in traction magnitude during pharmacological perturbation (Fig. 4D). In ten U2OS cells subjected to ROCK inhibition at *t* = 30 min followed by inhibitor washout at *t* = 75 min, experimentally measured traction decreased after inhibitor addition and gradually recovered following washout. Both models reproduced the overall decrease in traction following ROCK inhibition and the subsequent recovery after washout. TractionNet exhibited a larger relative reduction in predicted traction than U-Net, showing closer qualitative agreement with the measured temporal trend. Each cell’s measured and predicted trajectories were normalized to its own value at *t* = 0 min before averaging, so this panel assesses temporal trends rather than absolute-force calibration. Both models predicted traction from one normalized fluorescence frame at a time.

Selected U2OS and MDCK frames illustrate the spatial distribution of measured and predicted traction (Fig. 4E,F). In the U2OS example, TractionNet recovered several localized regions of elevated traction more clearly than U-Net.

Together, these results demonstrate that the performance advantage of TractionNet extends beyond the MEF training dataset, with consistent improvements in spatial traction reconstruction across independent U2OS acquisitions and MDCK cells imaged with a different adhesion marker.

## 3 Discussion

Traction inference from fluorescence images relates molecular organization to cellular mechanics without measuring substrate deformation for every image. We show that pretrained visual representations improve the reconstruction of spatially resolved traction forces from fluorescence images of adhesion-associated proteins. The gains of TractionNet were consistent across MEF cells, with ablation experiments demonstrating a substantial contribution from pretrained DINOv2 representations beyond that provided by the additional feature-extraction pathway, and were obtained from only 31 independent MEF cells despite the 4,518 paired images available. In the whole-frame MEF evaluation, TractionNet also showed less variation across seeds than U-Net (Supplementary Table S2). Although DINOv2 was trained on natural images without mechanical information [19], its representations may capture transferable spatial patterns that facilitate the extraction of traction-related features.

The design of TractionNet separates visual representation learning from supervised force prediction. Rather than replacing the task-specific convolutional pathway with a pretrained Transformer, the architecture keeps a dedicated convolutional force-reconstruction network and adds frozen DINOv2 representations through zero-initialized, additive multiscale adapters, so that pretrained features complement the spatial information learned from fluorescence and traction measurements. The same strategy may be useful for other microscopy tasks that require both localized predictions and information about broader cellular organization. Potential applications include the identification of focal adhesions, reconstruction of three-dimensional cellular force fields from fluorescence microscopy images, and inference of cellular deformation or other spatially distributed physical quantities.

The biological significance of improved traction reconstruction lies in the ability to relate the spatial organization of proteins associated with adhesions to the mechanical forces transmitted between cells and their surrounding matrix. Cellular traction is spatially heterogeneous and reflects the coordinated activity of the cytoskeleton and cell adhesions. By estimating spatially resolved traction fields from fluorescence images, TractionNet provides a complementary means of examining how molecular organization relates to mechanical force transmission. Such information may be valuable for investigating the spatial distribution of forces across adhesion sites, the organization of cellular contractility, and the redistribution of traction during cell migration or changes in cell adhesion. Moreover, traction inference from fluorescence images may extend the mechanical information available from imaging experiments in which substrate deformation was not measured.

The external evaluations indicate that the learned mapping from fluorescence to traction magnitude partly carries over beyond the MEF training system. TractionNet showed higher spatial agreement of traction magnitude than U-Net in U2OS and MDCK cells without additional model training, including transfer from MEF cells labeled for Zyxin to MDCK cells labeled for paxillin, although the absolute correlations were moderate and directional agreement was weak. Since both proteins are associated with adhesions between cells and the matrix, this result is consistent with the possibility that the model captures spatial features shared across fluorescence patterns from proteins associated with adhesions.

Several limitations should be acknowledged. First, all experimental data originate from a single published study [15]. Although the evaluation spans three cell types and distinct acquisitions, the training and external datasets were not generated independently of one another, and generalizability across a broader range of cell types, fluorescence markers, and laboratories remains to be established. Because acquisition groups were distributed across the MEF cross-validation folds, the cell-level evaluation does not establish independence from acquisition-specific effects. MDCK cells within the same cluster may also have correlated traction patterns. Second, the reference forces are traction fields reconstructed by traction force microscopy rather than direct force measurements. TractionNet therefore learns to reproduce a reconstruction with its own noise and regularization, and the reported accuracy is relative to that reference. Third, absolute force calibration in external experimental systems has not been established. The external evaluation used scale-invariant spatial correlations of traction magnitude, and the predictions retain the force scale of the MEF training data. Fourth, the evaluated fluorescence preprocessing relies on sequence-derived intensity statistics and segmentation masks, and performance under fully standalone single-image preprocessing remains to be established. Further evaluation on more diverse datasets would help determine the extent to which pretrained visual representations can support cellular mechanical inference across different biological contexts.

## 4 Methods

### 4.1 Experimental datasets and preprocessing

All fluorescence microscopy images and corresponding traction force measurements were obtained from the experimental dataset published by Schmitt et al. [15]. The MEF dataset was used for model development and threefold cross-validation, while the U2OS and MDCK datasets were used for external evaluation without additional training. No new experimental measurements were collected for this study. The primary dataset comprised 31 mouse embryonic fibroblasts (MEFs) cultured on 16 kPa substrates, with 4,518 frames retained after quality control. Each frame contained a Zyxin fluorescence image, two traction force components (*F*_*x*_ and *F*_*y*_), and a cell segmentation mask. The traction force components represent local traction stresses exerted by cells on the substrate surface and therefore have units of force per unit area. Images had a resolution of 496 × 496 pixels, corresponding to 0.34 µm per pixel, and were acquired at one-minute intervals.

Quality control was performed using cell area, total traction force, and total Zyxin fluorescence. Frames showing deviations greater than 20% from an 11-frame running median in any of these quantities were excluded. For each cell, we used segmentation masks to estimate mean fluorescence intensities inside and outside the cell across the recorded sequence. We used these same two intensity statistics to normalize each frame of that cell. The network received one normalized fluorescence channel per prediction. Within each cross-validation fold and acquisition group, we computed the spatial mean traction magnitude of each recorded frame, averaged those means over time for each training cell, and then averaged across the training cells. Both Cartesian force components were divided by 2.5 times this group mean for training and held-out cells in that fold. The normalized traction components and their magnitudes are dimensionless. Normalized measured forces below 0.4 were set to zero for the TractionNet and U-Net protocols. Supplementary Table S1 reports the whole-frame MEF metrics.

The masks also defined valid regions for training and evaluation and guided training crop selection. Valid regions were constructed by dilating the cell mask by 10 pixels and excluding a 24-pixel image border. During training, 256 × 256 patches were randomly cropped around locations within the cell mask. For whole-frame MEF inference with TractionNet and U-Net, images were padded to 512 × 512 pixels.

### 4.2 TractionNet architecture

TractionNet combines a ConvNeXt-based U-Net [23, 24] with pretrained visual representations from DINOv2 ViT-B/14 [18, 19]. The U-Net extracts spatial features learned for the task from single-channel Zyxin fluorescence images, while a parallel DINOv2 branch provides complementary pretrained representations. The DINOv2 backbone was frozen throughout training. TractionNet contained approximately 0.36 million trainable parameters, while the DINOv2 backbone contained approximately 86.6 million frozen parameters.

For DINOv2 feature extraction, fluorescence images were rescaled to 448 × 448 pixels, replicated across three channels, and normalized using ImageNet statistics. The ViT-B/14 encoder therefore produced a 32 × 32 token grid in which each token covers 8 × 8 native pixels. For whole-frame inference, the padded 512 × 512 image was rescaled by the same factor to 896 × 896 pixels, which gave a 64 × 64 token grid with the same 8-pixel token size. Intermediate representations from the 4th, 8th, and 12th transformer blocks were concatenated and projected into a shared 64-dimensional feature space. A spatial Transformer comprising two layers and four attention heads [25] was then applied to integrate information across spatial locations.

The resulting representations were incorporated into three U-Net skip connections through scale-specific, zero-initialized 1 × 1 convolutional adapters. Feature fusion was performed by element-wise addition:

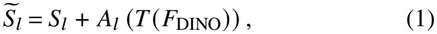

where *S*_*l*_ denotes the original U-Net feature map, *F*_DINO_ represents the pretrained features, *T* denotes the spatial Transformer, and *A*_*l*_ is the corresponding adapter, including spatial resizing.

The decoder predicts traction magnitude 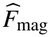 and orientation 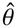, which are converted into Cartesian force components:

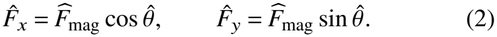

Angular error was calculated as the mean absolute wrapped difference between the predicted orientation and the measured traction direction at valid pixels with nonzero measured traction.

### 4.3 Model training and evaluation

We performed threefold cross-validation at the cell level, ensuring that all frames from the same cell belonged to a single fold. The three held-out folds contained 11, 12, and 8 cells, respectively. For each fold, models were trained on the remaining cells using three random seeds. The U-Net and GFNN baselines follow the architectures of Schmitt et al. [15] and were trained from scratch on the same cell-level folds with the same training-fold force normalization. GFNN uses a learned Fourier kernel of fixed size and therefore accepts only 256 × 256 inputs. Detailed model configurations, training settings, and evaluation procedures are provided in the Supplementary Information.

TractionNet and U-Net training employed random transposition and horizontal and vertical flipping, with corresponding transformations applied to the force vectors. For these models, the loss function combined magnitude reconstruction error and wrapped angular error:

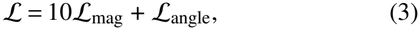

where

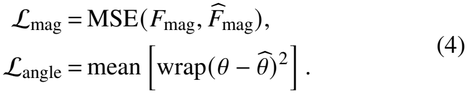

Both terms were computed within the valid spatial region, with the angular term restricted to pixels with nonzero measured traction magnitude and wrap(*a*) = ((*a* + π) mod 2π) − π.

TractionNet and U-Net were optimized using AdamW [26] with an initial learning rate of 10^−3^, a batch size of eight, and exponential learning-rate decay. Each epoch comprised 2,000 randomly sampled patches. The architecture was motivated by the hypothesis that pretrained visual representations could provide broader spatial context complementary to task-specific convolutional features. The architecture and hyperparameters were established through preliminary exploratory experiments on the MEF dataset and subsequently fixed for all reported cross-validation experiments. All models were trained for 80 epochs, and the final checkpoints were used for evaluation without using the test folds for checkpoint selection.

Prediction accuracy was quantified using Pearson correlation coefficients for traction magnitude and Cartesian force components, magnitude mean squared error, and angular error. Metrics were first calculated for individual frames, averaged within each cell, and subsequently averaged across held-out cells. Paired model comparisons were performed at the cell level using the Wilcoxon signed-rank test.

### 4.4 Conditional density analysis

Following Schmitt et al. [15], we characterized the agreement between predicted and experimentally measured traction magnitudes using conditional density analysis. The conditional distribution was defined as

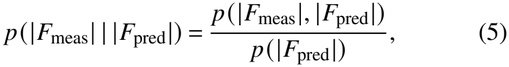

where the numerator denotes the joint distribution of measured and predicted traction magnitudes and the denominator is the marginal distribution of predicted magnitudes. For each predicted-magnitude bin, we calculated the conditional mean and standard deviation of the corresponding measured magnitudes. Thus, the conditional mean describes the average measured traction magnitude at a given predicted magnitude, while the conditional standard deviation quantifies the spread of measured values within that bin.

### 4.5 External generalization

We evaluated five cells from U2OS batch 1 (301 frames). We excluded two of the 12 cells in U2OS batch 2 because of poor image quality, leaving 10 cells (1,210 frames) for analysis. The MDCK dataset comprised 25 cells (1,041 frames) from the 17 clusters reported by Schmitt et al. [15]. We averaged the MDCK results across cells, so clusters contributed in proportion to their cell counts. For the external analysis, we applied the MEF checkpoints without additional training or target-domain force calibration. Model predictions retained the force scaling established during MEF training, whereas spatial correlations were evaluated against raw, unthresholded traction measurements from the external datasets. Because Pearson correlation is invariant to positive linear rescaling, this protocol assesses spatial agreement without requiring target-domain force calibration. External fluorescence images were normalized using the same cell-specific intensity normalization procedure as the MEF images. Spatial correlations were calculated using the original measured traction fields without thresholding (Fig. 4A–C).

## 5 Conclusion

We have demonstrated that pretrained visual representations can improve cellular traction force inference from fluorescence images of adhesion-associated proteins. By integrating frozen DINOv2 representations with a task-specific convolutional network, TractionNet improved traction magnitude and direction reconstruction across individually held-out fibroblasts. The improvements in spatial traction magnitude also extended to U2OS and MDCK cells without additional training or target-domain force calibration. Although absolute force calibration and directional accuracy remain limited across experimental systems, these results establish the potential of pretrained visual representations for quantitative mechanical inference when independent biological training samples are scarce.

## Author Contributions

Jie Yan designed the study. Hongfu Lou designed the model architecture, trained the model, and prepared the figures. Both authors interpreted the model outputs. Hongfu Lou wrote the first draft, which Jie Yan revised and proofread.

## Acknowledgments

The MBI Undergraduate Summer Training Programme (MUST) at the Mechanobiology Institute, National University of Singapore, initiated and supported this collaboration. The National Supercomputing Centre (NSCC) Singapore provided computing resources.

J. Y. was supported by the Singapore Ministry of Education Academic Research Fund Tier 2 (MOE-T2EP50123-0008) and by the National Research Foundation Singapore through the Mechanobiology Institute Mid-Sized Grant (NRF-MSG-2023-0001).

## Data and Code Availability

The raw and processed traction force microscopy data from Schmitt et al. [15] are available at https://uchicago.box.com/s/663yzjrxh41antctsyu2i872artqrmtd. The authors will release the TractionNet source code publicly on GitHub upon journal publication.

## Declaration of AI Assistance

Claude was used to assist with code development, while OpenAI Codex and ChatGPT were used to assist with manuscript drafting, polishing, review, and reference checking. The authors reviewed the AI-assisted outputs and take full responsibility for the manuscript.

