## Supplementary Information for "TractionNet: Pretrained Visual Representations for Cellular Traction Force Inference"

### Supplementary Results

#### S1. Whole-frame performance on held-out MEF cells

Table S1 summarizes TractionNet and U-Net performance on the 31 held-out MEF cells.

**Supplementary Table S1.** Whole-frame performance on held-out MEF cells.

| Model | $R_{\text{mag}}$ ↑ | $R_{\text{vec}}$ ↑ | MSE↓ | Angle↓ |
| --- | --- | --- | --- | --- |
| **TractionNet** | **0.7017** | **0.6908** | **0.2187** | $46.43^\circ$ |
| U-Net | 0.6027 | 0.5154 | 0.3219 | $61.35^\circ$ |

Values are means across the three seed summaries after metrics were first averaged over the cells held out for testing for each seed. This is the same aggregation at the cell level used in the main text. MSE is reported in the normalized force scale.

#### S2. Stability across folds and random seeds

Using the whole-frame evaluation, we assessed whether the performance advantage depended on a particular cell split or random initialization. For every fold, we paired the TractionNet and U-Net result obtained with the same seed and calculated $\Delta R_{f,s} = R_{\text{TractionNet},f,s} - R_{\text{U-Net},f,s}$. The fold summaries in Table S2 are means and sample standard deviations across the three seeds. TractionNet outperformed U-Net in all 9/9 paired comparisons between folds and seeds. The smallest paired gain was $\Delta R = 0.0555$, and the largest was 0.1974; the latter occurred in fold 2, where U-Net was particularly variable across seeds. Thus, the sign of the model advantage was stable even though the magnitude of the advantage varied between folds held out for testing. Supplementary Fig. S1 shows the training loss over all 80 epochs for these runs.

**Supplementary Table S2.** Robustness across folds, random seeds, and paired cell-level comparisons.

| Fold | TractionNet $R_{\text{mag}}$ | U-Net $R_{\text{mag}}$ | $\Delta R$ |
| --- | --- | --- | --- |
| Fold 0 | $0.7333 \pm 0.0031$ | $0.6732 \pm 0.0026$ | $+0.0601 \pm 0.0022$ |
| Fold 1 | $0.6787 \pm 0.0014$ | $0.5750 \pm 0.0419$ | $+0.1037 \pm 0.0430$ |
| Fold 2 | $0.6929 \pm 0.0077$ | $0.5472 \pm 0.0540$ | $+0.1458 \pm 0.0481$ |
| **Overall** | $0.7017 \pm 0.0021$ | $0.6027 \pm 0.0268$ | $+0.0991 \pm 0.0248$ |

| Paired comparison | Mean $\Delta R$ | Bootstrap 95% CI | Wilcoxon $p$ |
| --- | --- | --- | --- |
| TractionNet vs. U-Net | +0.0991 | [0.0769, 0.1227] | $9.31 \times 10^{-10}$ |

Each fold entry is mean ± sample SD across the three seeds, with each seed value first averaged over that fold's cells held out for testing. The overall row first pools all 31 cells within each seed and then reports the mean ± sample SD across the three seeds. $\Delta R$ is calculated after the same aggregation at the cell level. For the paired comparison summary, the confidence interval for the mean cell-level paired difference was estimated by 10,000 bootstrap resamples of the 31 held-out cells. The Wilcoxon test was two-sided and paired. TractionNet won all 9/9 fold-seed comparisons.

### Supplementary Methods

#### S3. Data preprocessing and normalization

Paired fluorescence and traction force measurements were obtained from the dataset of Schmitt *et al.* [1]. The primary dataset contained 31 mouse embryonic fibroblasts (MEFs) imaged at one minute intervals. Images were downsampled two fold from 0.17 µm per pixel to 0.34 µm per pixel and stored as $496 \times 496$ pixel fields. Each frame contained the Cartesian traction components $F_x$ and $F_y$, a cell mask, and a Zyxin fluorescence image. Quality control used three scalar time series: cell area, total traction magnitude, and total Zyxin fluorescence. Frames in which any quantity differed by more than 20% from its running median over 11 frames were excluded, leaving 4,518 paired frames.

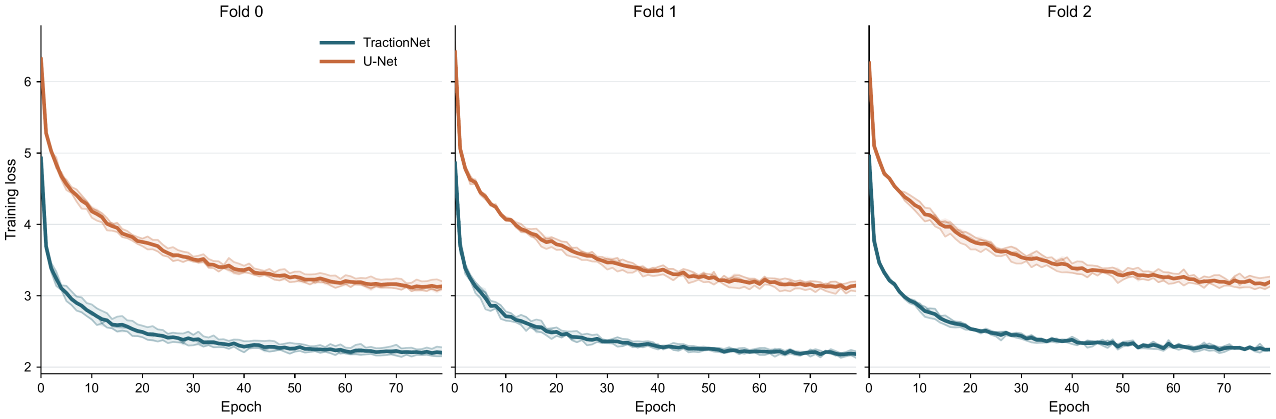


**Supplementary Figure S1.** Training loss for TractionNet and U-Net. Each panel shows one cross-validation fold. Thin lines show individual runs, thick lines show the mean over three seeds, and shading shows one sample standard deviation across seeds. The horizontal axis uses zero-based epoch indices, so index 79 corresponds to the final checkpoint after 80 epochs.

For each cell, we used segmentation masks to define the intracellular and extracellular regions and estimated their mean fluorescence intensities, $\mu_{\text{in}}$ and $\mu_{\text{out}}$, across the recorded sequence. Both statistics were held fixed when normalizing the frames from that cell. The network received one normalized fluorescence frame per prediction.

$$Z_{\text{norm}} = \max\left(\frac{Z - \mu_{\text{out}}}{\mu_{\text{in}} - \mu_{\text{out}}}, 0\right). \tag{1}$$

Force normalization for the MEF analysis is described in Methods 4.1 of the main text.

Cell masks also guided training crop selection and defined valid regions for the loss and evaluation metrics. The valid region was formed by dilating the cell mask by 10 pixels and removing a 24 pixel image border to reduce edge artifacts in the reconstructed traction field. Training used $256 \times 256$ pixel crops centered on randomly sampled locations within cells. At inference, each $496 \times 496$ image was padded to $512 \times 512$ pixels and processed as a complete field.

### S4. Validation across folds, model training, and statistical evaluation

All frames from a cell were assigned to the same fold. Cells were first grouped by acquisition identifier and then shuffled within group with a fixed split seed; group members were distributed across three folds in round robin order with a random offset specific to each group. The folds held out for testing contained 11, 12, and 8 cells, leaving 20, 19, and 23 training cells, respectively. No validation subset was removed from the training cells. Each fold was trained with three random seeds, and each model was trained for 80 epochs. The final checkpoint at epoch 80 was used for evaluation without using the test fold to select it. The learning rate followed an exponential schedule with per-epoch factor $0.99^{300/80}$.

The architectures and training settings of TractionNet, U-Net, and GFNN are summarized in Tables S3 and S4. The U-Net path used ConvNeXt blocks [2, 3]. In the parallel pretrained branch, the single-channel normalized fluorescence image was clipped after division by six, replicated to three channels, and resized to $448 \times 448$ pixels for each $256 \times 256$ crop. This produced a $32 \times 32$ token grid with the ViT-B/14 patch size, so that each token covered $8 \times 8$ native pixels, followed by ImageNet channel normalization. The same rescaling factor $(14/8)$ was used for whole-frame inference, in which the padded $512 \times 512$ image was resized to $896 \times 896$ pixels and produced a $64 \times 64$ token grid. The spatial Transformer contains no learned positional embedding and was applied to this larger grid without modification. Representations from DINOv2 ViT-B/14 blocks 4, 8, and 12 [4, 5] were concatenated and projected from 2,304 to 64 channels. A spatial Transformer with two layers and four heads [6] mixed the projected token grid. Three adapters initialized to zero used $1 \times 1$ convolutions to map this representation to the corresponding U-Net skip channels. Adapted features were added elementwise to encoder skips at levels 1–3 before decoding. The pretrained DINOv2 backbone remained frozen and in evaluation mode throughout training. In the random-initialization ablation, the same DINOv2 encoder was instantiated without pretrained weights and was also frozen, isolating the contribution of pretrained representations.

The network predicted normalized traction magnitude and orientation. Angular error was calculated as the mean absolute wrapped difference between the predicted orientation and the measured traction direction at valid pixels with nonzero measured traction.

The loss was

$$\mathcal{L} = 10\,\text{MSE}(F_{\text{mag}}, \widehat{F}_{\text{mag}}) + \text{mean}\left[\text{wrap}(\theta - \widehat{\theta})^2\right], \tag{2}$$

where the angular term was evaluated only at valid pixels with nonzero measured traction and $\text{wrap}(a) = ((a+\pi) \bmod 2\pi) - \pi$. Random transposition and horizontal and vertical flips were applied during training, with the corresponding transformations applied to force vectors.

For each frame, $R_{\text{mag}}$ was the Pearson correlation between predicted and measured force magnitudes across valid pixels. $R_{\text{vec}}$ was the Pearson correlation after concatenating the valid pixel $F_x$ and $F_y$ values. Frame level metrics were first averaged within each cell held out for testing, then averaged within each seed summary, and finally averaged across the three seeds. The main comparisons therefore treated cells as the independent units and used two sided Wilcoxon signed rank tests for paired model comparisons. Table S1 uses this same aggregation.

**Supplementary Table S3.** Model architectures.

| | TractionNet | U-Net | GFNN |
| --- | --- | --- | --- |
| Source | This study, built on the ConvNeXt U-Net of Schmitt et al. [1] | Schmitt et al. [1] | Schmitt et al. [1] |
| Core network | ConvNeXt U-Net; base width 4; three downsampling stages | ConvNeXt U-Net; base width 4; three downsampling stages (stride 4); four ConvNeXt blocks per stage; $7 \times 7$ kernels; inverted-bottleneck factor 4 (8 in the output head); dropout 0.1 | Two convolutional blocks (64 channels, $3 \times 3$ depthwise convolution, two $1 \times 1$ convolutions, sine activation) and a $1 \times 1$ convolution to three channels, followed by a learned Fourier-domain kernel of size $3 \times 256 \times 129$ |
| Pretrained branch | Frozen DINOv2 ViT-B/14; blocks 4, 8, and 12; $448 \times 448$ input per $256 \times 256$ crop ($32 \times 32$ tokens; $896 \times 896$ for a padded $512 \times 512$ frame, $64 \times 64$ tokens); 64-channel projection; two-layer, four-head spatial Transformer (feed-forward width 256, dropout 0.1); three zero-initialized $1 \times 1$ adapters added to skip features at levels 1–3 | None | None |
| Output | Traction magnitude and orientation, converted to $F_x$ and $F_y$ | Traction magnitude and orientation, converted to $F_x$ and $F_y$ | $F_x$ and $F_y$, computed as $\nabla\phi + \psi\nabla\chi$ |
| Input size | $256 \times 256$ crops in training; complete frame padded to $512 \times 512$ at inference | $256 \times 256$ crops in training; complete frame padded to $512 \times 512$ at inference | $256 \times 256$ window around the cell bounding box |
| Inference | One deterministic pass | Mean of five forward passes with dropout active | One pass |
| Parameters | 362,326 trainable; 86,580,480 frozen (DINOv2); 86,942,806 total | 214,054 | 166,723 |

### S5. Baseline models and evaluation procedures

**Baseline models.** The U-Net and GFNN baselines follow the architectures of Schmitt *et al.* [1], which are described there in full. The U-Net is a PyTorch implementation of the ConvNeXt U-Net, and GFNN uses the released model code. Each model was trained from scratch on the same three cell-level folds as TractionNet, with the same frame-level quality control and training-fold-only force normalization (S3). Architectures and training settings are listed in Tables S3 and S4.

**Evaluation procedures.** TractionNet and U-Net were evaluated on complete frames padded to $512 \times 512$ pixels, inside the valid region, against measured forces thresholded at 0.4. GFNN takes a $256 \times 256$ input and was evaluated on a $256 \times 256$ window around the cell bounding box, using all pixels of the window and a measured-force threshold of 0.5 (Fig. 2B). For the angular-difference distributions and conditional densities (Fig. 2C and E–G), TractionNet and U-Net were evaluated as for Fig. 2B and GFNN on its $256 \times 256$ window, inside the valid region, with a threshold of 0.4 for all three models.

**U-Net baseline and the ablation without the DINOv2 branch.** The U-Net baseline (214,054 parameters) is the ConvNeXt U-Net of Schmitt *et al.* The ablation without the DINOv2 branch (Fig. 2H; 106,910 parameters) is the convolutional pathway of TractionNet, trained from scratch with the TractionNet training settings. Both networks have three downsampling stages and the same block configuration; their encoders have 86,812 and 86,664 parameters, respectively. In the baseline decoder (127,242 parameters), features are upsampled by nearest-neighbor interpolation, concatenated with the skip features, and processed by ConvNeXt blocks at the concatenated width, followed by a $3 \times 3$ convolution. In the TractionNet decoder (20,246 parameters), features are upsampled bilinearly and reduced by a $1 \times 1$ convolution to the skip width before the ConvNeXt blocks. The baseline also contains a $3 \times 3$ convolution at the end of its input stage and before its output head, and its dropout layers are active at inference, where five forward passes are averaged. The TractionNet pathway applies dropout during training only.

**Whole-frame angular error.** In the whole-frame evaluation, the mean absolute angular error of the orientation output at pixels with nonzero measured traction was $46.4^\circ \pm 9.4^\circ$ for TractionNet and $61.4^\circ \pm 8.3^\circ$ for U-Net (mean $\pm$ standard deviation across the 31 cells).

**External angular error.** For each external cell, the absolute wrapped difference between the predicted and measured traction direction was averaged over valid pixels with nonzero raw (unthresholded) measured traction in every frame, then

**Supplementary Table S4.** Training and evaluation settings.

**(A) Settings shared by all models**

| Setting | Value |
| --- | --- |
| Cross-validation | Three folds at the cell level (11, 12, and 8 cells held out; 20, 19, and 23 training cells); three random seeds per fold |
| Epochs; checkpoint | 80 epochs; final checkpoint |
| Force normalization | Training-fold-only scale: $\lvert F\rvert/(2.5\,\mu_F)$, with $\mu_F$ the mean traction magnitude of the training cells in the same acquisition group |
| Fluorescence input | Single normalized frame (S3) |
| Pixel-level distributions (Fig. 2C,E–G) | TractionNet and U-Net as in Fig. 2B; GFNN on its $256 \times 256$ window; valid region; measured-force threshold 0.4 |

**(B) Model-specific settings**

| | TractionNet | U-Net | GFNN |
| --- | --- | --- | --- |
| Optimizer | AdamW; learning rate $10^{-3}$; weight decay 0.01 [7] | AdamW; learning rate $10^{-3}$; weight decay 0.01 [7] | Adam; learning rate $10^{-4}$ (input network) and $10^{-2}$ (kernel) |
| Learning-rate schedule | Exponential decay; per-epoch factor $0.99^{300/80}$ | Exponential decay; per-epoch factor $0.99^{300/80}$ | Constant |
| Batch size | 8 | 8 | 4 |
| Samples per epoch | 2,000 random crops | 2,000 random crops | All training frames |
| Loss | $10\times$ magnitude MSE plus mean squared wrapped angular error, within the valid region | $10\times$ magnitude MSE plus mean squared wrapped angular error, within the valid region | MSE of $(F_x, F_y)$ over all pixels of the window, plus 0.1 times the summed squared kernel magnitude excluding the zero-frequency mode |
| Gradient clipping | None | None | Norm 0.5 |
| Augmentation | Random transposition and horizontal and vertical flips | Random transposition and horizontal and vertical flips | None |
| Input preprocessing | Normalized fluorescence | Normalized fluorescence | Normalized fluorescence; Fourier low-pass removing modes of radial index above 50 |
| Training force threshold | 0.4 | 0.4 | 0.5 |
| Evaluation (Fig. 2B) | Complete frame padded to $512 \times 512$; valid region; measured-force threshold 0.4 | Complete frame padded to $512 \times 512$; valid region; measured-force threshold 0.4 | $256 \times 256$ window around the cell bounding box; all pixels; measured-force threshold 0.5 |

over cells and over the nine MEF-trained checkpoints. The results are given in Table S5. Randomly oriented vectors give $90^\circ$. No magnitude threshold was applied to the measured fields.

### S6. External generalization

To assess the robustness of external generalization, we evaluated TractionNet and U-Net on independent U2OS and MDCK datasets. All nine checkpoints per model, corresponding to three cell-level folds and three random seeds, were used. The analysis included all five cells from U2OS batch 1, ten of the twelve cells from U2OS batch 2, and 25 MDCK cells from 17 clusters. Two cells from U2OS batch 2 were excluded because of poor image quality. External fluorescence images were normalized using the same cell-specific intensity normalization procedure as the MEF images. The spatial correlation analysis used raw, unthresholded measured traction fields and a fixed spatial validity region, without a target-domain force baseline, force scale, or normalized-force threshold. Table S5 reports the resulting spatial correlations together with the angular error.

**Supplementary Table S5.** External evaluation on U2OS and MDCK datasets.

| | | Angular error (deg) | | $R_{\mathrm{mag}}$ | | | |
| --- | --- | --- | --- | --- | --- | --- | --- |
| Dataset | $N$ | TractionNet | U-Net | TractionNet | U-Net | $\Delta R$ | 95% CI for $\Delta R$ |
| U2OS batch 1 | 5 | 78.7 | 85.0 | 0.3331 | 0.2565 | +0.0766 | [0.0079, 0.1453] |
| U2OS batch 2 | 10 | 74.9 | 83.3 | 0.3713 | 0.2048 | +0.1665 | [0.1410, 0.1963] |
| MDCK | 25 | 78.7 | 86.8 | 0.4212 | 0.2843 | +0.1370 | [0.0979, 0.1747] |

$N$ denotes the number of cells. Angular error is the mean absolute wrapped angular difference at valid pixels with nonzero measured traction, averaged across cells and nine checkpoints. Random orientations give an expected error of $90^\circ$. For each cell, $R_{\mathrm{mag}}$ was averaged over frames and nine checkpoints using raw, unthresholded measurements within the fixed valid region. $\Delta R$ is the mean paired difference in $R_{\mathrm{mag}}$ (TractionNet minus U-Net). The 95% confidence intervals are the 2.5th and 97.5th percentiles of the mean differences from 10,000 paired bootstrap resamples of cells within each dataset.

[7] Ilya Loshchilov and Frank Hutter. “Decoupled Weight Decay Regularization”. In: *International Conference on Learning Representations*. 2019.
